# Migrating interneurons regulate blood flow during brain development

**DOI:** 10.64898/2026.12.22.776008

**Authors:** Carlos Flores Clara, Eileen Brower, Nikoletta Bourtouli, Anna Alikhanbeigi, Catalina Álvarez de la Rosa Giráldez, Max Speek, Charlotte Smeets, Laura Koldenhof, Mario Barrera Roman, Anne Rios, Cecilia Heus, Youri Adolfs, Danny van Nuijs, Rolf Urbanus, Rahul Pandit, Kimberly Siletti, Roger Adan, Cora Nijboer, Liv Nalan, Frank Meye, Onur Basak, Carla Gomes da Silva

## Abstract

Interneuron dynamics, including migration and circuit integration, as well as the expansion of the vascular network are concomitant developmental processes of the mammalian brain. Our previous work revealed that interneurons are largely restricted from interacting with the vascular network via unidirectional contact repulsion (UCoRe) mediated by early generated oligodendrocyte precursor cells (OPCs). This process is essential for the proper guidance of interneurons in the developing cortex. Here we describe that some interneurons maintain a privileged access and stable association to the developing vascular network during migration. We discovered that this association is triggered by and benefits blood vessels (BVs). We demonstrate for the first time that vascular plasticity recruits migrating interneurons to regulate hemodynamic processes during embryogenesis. Our work shows that BVs and interneurons establish symbiotic relationships in the developing brain. In one hand, the vascular network attracts OPCs to guide interneuron migration and in the other hand some interneurons help stabilizing blood vessels to facilitate blood circulation. Both processes are key steps of corticogenesis.

## INTRODUCTION

Neuronal circuits and vascular networks develop concomitantly during embryogenesis in the mouse and human^1^. The expansion of the vascular network occurs at a stage in which a multitude of neural cells migrate to form cortical territories^2,3^. Blood vessels (BVs) are depicted as the building blocks of a network that supports neuronal circuit formation by creating microenvironments promoting proliferation, migration and neuronal differentiation^4^. For instance, we and others have shown that early generated oligodendrocyte precursor cells (EG OPCs), use the vasculature to migrate towards cortical regions while helping guiding interneuron migration^3,5^. Also, microglia invading the cerebral cortex during brain development use the vascular network to spread through the brain^6^. Reciprocal interactions from neural cells to blood vessels have also been identified during postnatal maturation. For instance, a role of OPCs in angiogenesis has previously been described^7^. OPCs physically interact with tip cells in the developing white matter (WM), regulating BV density and attenuating susceptibility to hypoxia insult, in a Wnt-dependent manner^7^. Constitutive expression of hypoxia inducible factor 1/2a (HIF1/2a) in OPCs results in hypervascularization and OPC loss results in decreased vascular density^8,9^. Microglia are also involved in the fusion of vascular tip cells in the periventricular vascular plexus and probably functioning as guidepost cells for astrocytes targeting BVs^6,10^. Here we describe for the first time a new form of neurovascular communication helping to stabilize BVs promoting blood circulation unexpectedly mediated by migrating interneurons.

The vascular network is largely restricted to migrating interneurons via the mechanism of Unidirectional Contact Repulsion (UCoRe) that we have previously identified^3^. Migrating OPCs repel interneurons from blood vessels promoting their integration into cortical territories. Here we observed however that in precise anatomical localizations, some interneurons are allowed to interact and establish stable associations with some BV segments. Interestingly, these early-CGE derived interneurons derive from a lineage that gives rise to EG OPCs and leptomeningeal cells^11^. These findings support the previous evidence that some ventral progenitors have the potential to generate both interneurons or EG OPCs^12^. We also discovered that these interneurons are recruited to BVs with an altered hemodynamic state. The elimination of CGE-derived interneurons worsens vascular stress leading to more intravascular accumulation of red blood cells and build-up of intravascular hypoxia. In the adult brain, it is well established that CGE-derived interneurons have vasomodulatory functions in nearby BVs, promoting vasodilation or vasoconstriction, depending on the neuromodulator molecule released^13,14^. These functions are related to changes in neuronal activity. Here we demonstrate for the first time that some migrating interneurons establish stable interactions with blood vessels already during embryonic development, well before the onset of synaptogenesis and overt neuronal activity. This work reveals an unexpected symbiotic partnership between the vascular network and neuronal communities. Blood vessels guide interneuron migration and migrating interneurons help stabilizing the developing vascular network to facilitate brain circulation during embryonic development.

## Results

### Pdgrα lineage migration dynamics reveals a new mode of interaction with blood vessels

Migrating cells from Pdgfrα-derived lineage are found in the developing cortex at the onset of forebrain angiogenesis^15^. This lineage includes neural progenitor cells (NPs), VLMCS and EG OPCs derived from the medial ganglionic eminence (MGE)^16^. The larger fraction of myelinating OPCs in the cerebral cortex derive from *Emx1* progenitors lining the ventricle of the cortical plate at postnatal stages (PN OPCs) and are generated at neonatal and postnatal periods^16^. EG OPCs are not associated to cortical myelination and hence their role in corticogenesis remains partially uncovered. We have previously shown that EG OPCs migrate extensively through the brain parenchyma using BVs as migratory substrate while guiding MGE-derived interneuron migration^3^. While performing this task, they could have an essential role in mediating regional-specific regulation of vascular organization. To identify vascular domain-specific signals mediating regional regulation of angiogenesis and neuronal circuit formation, we genetically traced cells from the Pdgfrα lineage at the embryonic stages E11.5 and E12.5. For this, we used the conditional transgenic mouse model *B6.129S-Pdgfratm1.1(cre/ERT2)Blh/J*, from here on called PdgfrαCreER^T2^, to induce the expression of the Tdtomato fluorescent protein. Tdtomato gene was carried by the mouse line *B6.Cg-Gt(ROSA)26Sortm14(CAG-tdTomato)Hze/J* (Ai14) and tamoxifen-induced Cre recombination set its expression at the desired time window. We then analyzed the migratory behavior of Pdgfrα-derived cells in the developing cortex by performing live cell imaging on organotypic brain slices at E14.5, E16.5 and E18.5. BVs were stained with IsolectinB4 (IB4) conjugated with a fluorophore. This dye is widely used in live cell imaging of brain vasculature during developmental stages^3,5^ (**Figure 1A; Supplemental videos 1A-1C**). We then performed an unbiased principal component analysis (PCA) of main parameters describing their dynamic properties during movement, such as velocity of migration, net displacement, directionality and time of interaction with BVs. We observed less dispersion of the datapoints at E18.5, when compared with the two other timepoints considered in the analysis (**Figure1B**). The principal components 1 and 2 (PC1 and PC2) characterizes approximately 63.0% of the variance of the TdCells behavior in the cortical plate between E14.5 and E18.5. PC1 is defined by movement-associated variables such as mean velocity and maximum displacement. TdCells localized in the cortical plate exhibit a significant reduction in average velocity of migration during the period of embryonic development considered. Additionally, the maximum displacement (**Figure 1C**) and length of path (**Figure 1D**) follow the same trend, while the fraction of time of immobility significantly increases (**Figure 1E**). Differences in the interaction of TdCells with BVs at different embryonic stages are captured by PC2. Specifically referring to the total percentage of time of interaction with BVs, we observed a significant increase in the interaction from E14.5 to E16.5 and E18.5 (**Figure 1F**). Of note, we also quantified a significantly larger fraction of TdCells considered in the analysis that did not move during the entirety of the live imaging, (E14.5: 22.7%; E16.5: 58.0%; E18.5: 69.1%) (**Figure 1G**). A closer analysis revealed that the non-moving fraction of TdCells in the cortical plate could be further sub-clustered into perivascular or non-perivascular TdCells based on their time of interaction with BVs. Perivascular TdCells are characterized by both spending the entirety of the time interacting with BVs and not moving. According to this new classification, perivascular TdCells can be found at the three developmental stages considered (E14.5: 0.76%; E16.5: 26.5%; E18.5: 39.9% of the total TdCells (**Figure 1H-J**). Interestingly, these perivascular TdCells labelled at E11.5 and E12.5 are not exclusively found in the developing cortical plate but appear in conserved and specific locations throughout the embryonic brain at neonatal stages (**Figure 1H-J**). We named these regions hotspots for perivascular TdCells. We also noticed that the location of these hotspots was age dependent and its localization in the embryonic brain conserved. We also calculated the average number of perivascular TdCells in BV segments in hotspot *vs.* cold spot regions. We counted an average of 6 perivascular TdCells *per* BV segment in ventral to dorsal hotspots as opposed to 1 perivascular TdCell per BV segment in cold spots. This number was also relatively conserved across developmental stages and between hotspot regions (**Figure 1H-1J**). Perivascular associations of OPCs are often linked to pathological conditions such as multiple sclerosis (MS) or abnormal signaling^5,17^. We then wondered what the cellular identity of the perivascular TdCells in cortical hotspot localizations would be.

**Figure 1.**
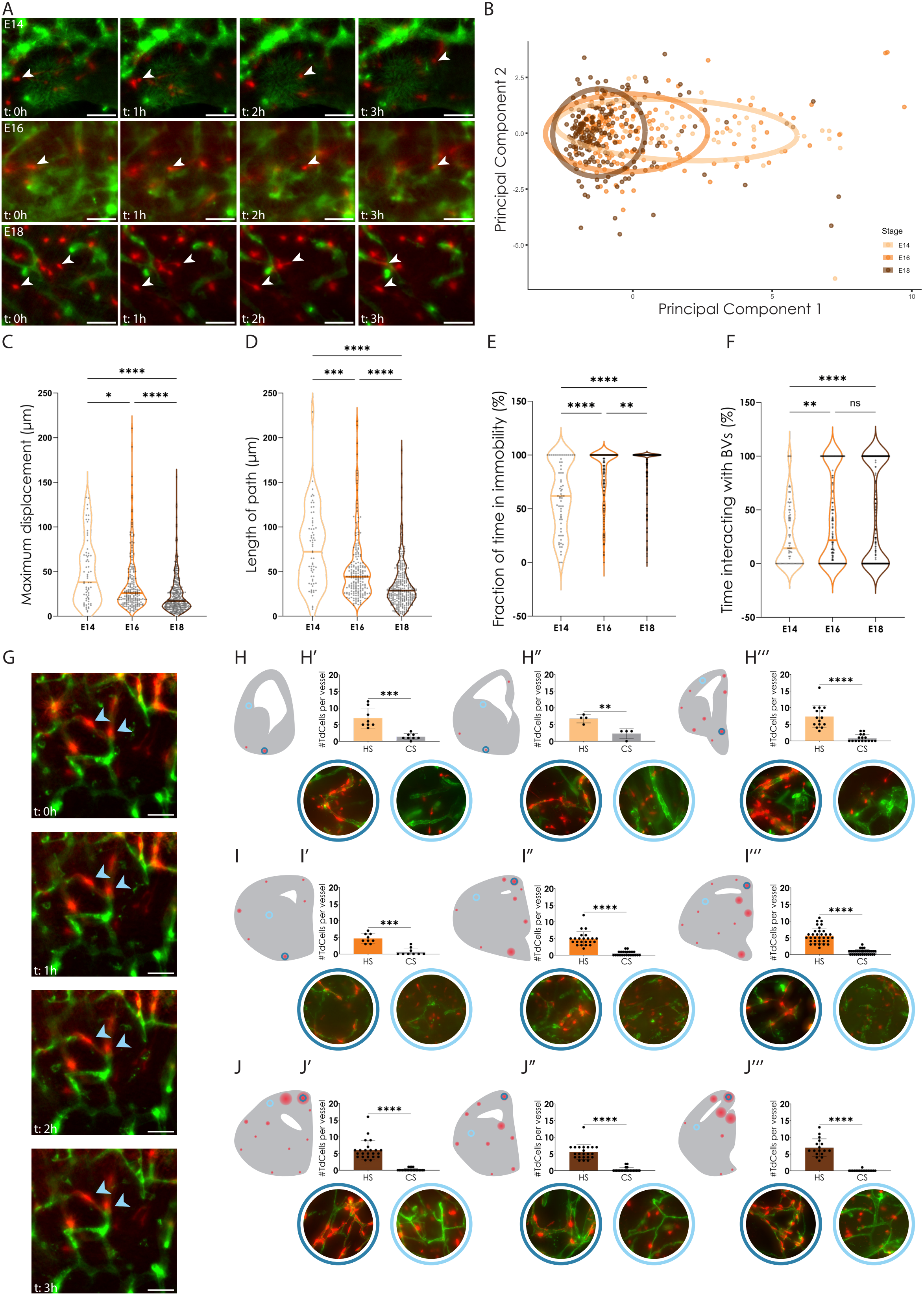
– Cells from Pdgfrα lineage show distinct migratory properties during embryonic development. (A) Cells from Pdgfrα lineage (TdCells) show reduction in migratory behavior during brain maturation. White arrow heads indicate the position of TdCells over time. Scale bar: 50 µm (B) Principal component analysis (PCA) displaying the segregation of TdCells according to developmental age. (C) The maximum displacement (µm) of TdCells significantly decreases from E14.5 until E18.5. *p=0.0339. (D) The length of the path taken by TdCells significantly decreases from E14.5 until E18.5. ***p=0.0006. (E) TdCells spend a significant percentage of time in immobility from E14.5 until E18.5. **p=0.0047. (F) Td cells spend a significantly larger amount of time interacting with blood vessels (BVs) from E16.5. **p=0.0044. (G) Some TdCells spend the entirety of the time associated with BVs in a perivascular configuration. These cells were named as perivascular TdCells. Blue arrow heads indicate the position of two perivascular TdCells during 3h of time lapse imaging. Scale bar: 50 µm. (H) Red dots indicate the positions of hotspots for perivascular TdCells in rostral levels of the brain at E14.5. The dark blue circle indicates the position of the hotspot illustrated in the circle below. The light blue circle indicates the position of the region away from the hotspot for perivascular TdCells illustrated in the circle below. (H’-H’’’) The histograms indicate the number of perivascular TdCells in hotspots (orange) and in cold spots (gray) for perivascular TdCells from rostral to caudal regions, respectively. H’ ***p=0.0009; H’’ **p=0.004; H’’’ ****p<0.0001. (I) Red dots indicate the positions of hotspots for perivascular TdCells in the developing brain at E16.5. The dark blue circle indicates the position of the hotspot illustrated in the circle below. The light blue circle indicates the position of the region away from the hotspot for perivascular TdCells illustrated in the circle below. (I’-I’’’) The histograms indicate the number of perivascular TdCells in hotspots (orange) and in cold spots (gray) for perivascular TdCells from rostral to caudal level. I’ ***p=0.004; I’’-I’’’p<0.0001. (J) Red dots indicate the positions of hotspots for perivascular TdCells in the developing brain at E18.5. The dark blue circle indicates the position of the hotspot illustrated in the circle below. The light blue circle indicates the position of the region away from the hotspot for perivascular TdCells illustrated in the circle below. (J’-J’’’) The histograms indicate the number of perivascular TdCells in hotspots (orange) and in cold spots (gray) for perivascular TdCells from rostral to caudal levels. J’-J’’’ ****p<0.0001.

### Perivascular TdCells correspond to a mixed population including ventrally generated GABAergic immature interneurons

Pdgfrα lineage identity at E11.5 and E12.5 has been previously described at the single-cell resolution. Marques and collaborators found that Pdgrα lineage labeled at this embryonic stage corresponds to a heterogeneous group in the developing mouse brain, including four clusters of neuronal progenitor cells (NPs), OPC progenitors, committed OPCs and leptomeningeal cells^11,15^. We observed that perivascular TdCells labelled between E11.5 and E12.5 no longer express Pdgfrα at E18.5, 6 days after lineage tracing (**Figure 2A**). We then investigated whether perivascular Tdcells would also be generated after or before E11.5 and E12.5, corresponding to a cell population generated more widely during embryonic development. We performed double tamoxifen injection on pregnant females at the embryonic stages E14.5 and E15.5 (**Figure 2B)** or at the gestational stage E8.5 and E9.5 (**Figure 2C**). We detected a 15-fold decrease in the number of perivascular TdCells in the cortex of E18.5 embryos injected between E14.5 and E15.5 (**Figure 2D**). On the contrary, perivascular TdCells labeled between E8.5 and E9.5 covered the entire endothelium of E18.5 embryos (**Figure 2E**). This means that perivascular TdCells labeled between E11.5 and E12.5 correspond to the last labeled cells from a wave of cells with potential to become perivascular invading the cerebral cortex during the entire period of embryogenesis. To confirm the identity of perivascular TdCells, we used the hotspot location of perivascular cells labeled between E11.5 and E12.5 to FACS-sort Ai^+^ cells for single cell transcriptomic analysis (**Figure 2F**). We FACS-sorted Ai^+^ (Tdtomato) cells from the major cortical hotspot for perivascular TdCells (prospective motor cortex) labeled between E11.5 and E12.5, from 3 E18.5 embryos. We isolated and analyzed a total of 2965 Ai^+^ cells. We also included in the analysis a total of 17878 Ai^-^ cells from the surrounding tissue. With the entirety of the cells, we built a UMAP to then identify cell clusters. We identified a total of 25 clusters from which the clusters 10 (OPCs), 11(Neural stem/precursor cells from the inhibitory lineage), 18 (pericytes), 20 (neurons) and 22 (immature neurons/reelin positive cells) derive from the Pdgfrα lineage labelled between E11.5 and E12.5 (**Figure 2G**). This classification stems from an enrichment analysis comparing Ai^+^ to the negative control. We generated another UMAP with only Ai^+^ cells (**Figure 2H**). We confirmed that at E18.5 Pdgrα was expressed mainly in cluster 10, corresponding to OPCs (**Figure 2I**). Cluster 20 was enriched in cells expressing reelin (**Figure 2J**). Since only of the samples contained reelin^+^ cells, we hypothesized that this cluster resulted from contamination from meninges and included Cajal-Retzius cells. Cluster 11 and 22 contained cells expressing Dlx2 (**Figure 2K**) and Kcnj8 expressing pericytes were clustered in cluster 18 (**Figure 2L**).

**Figure 2.**
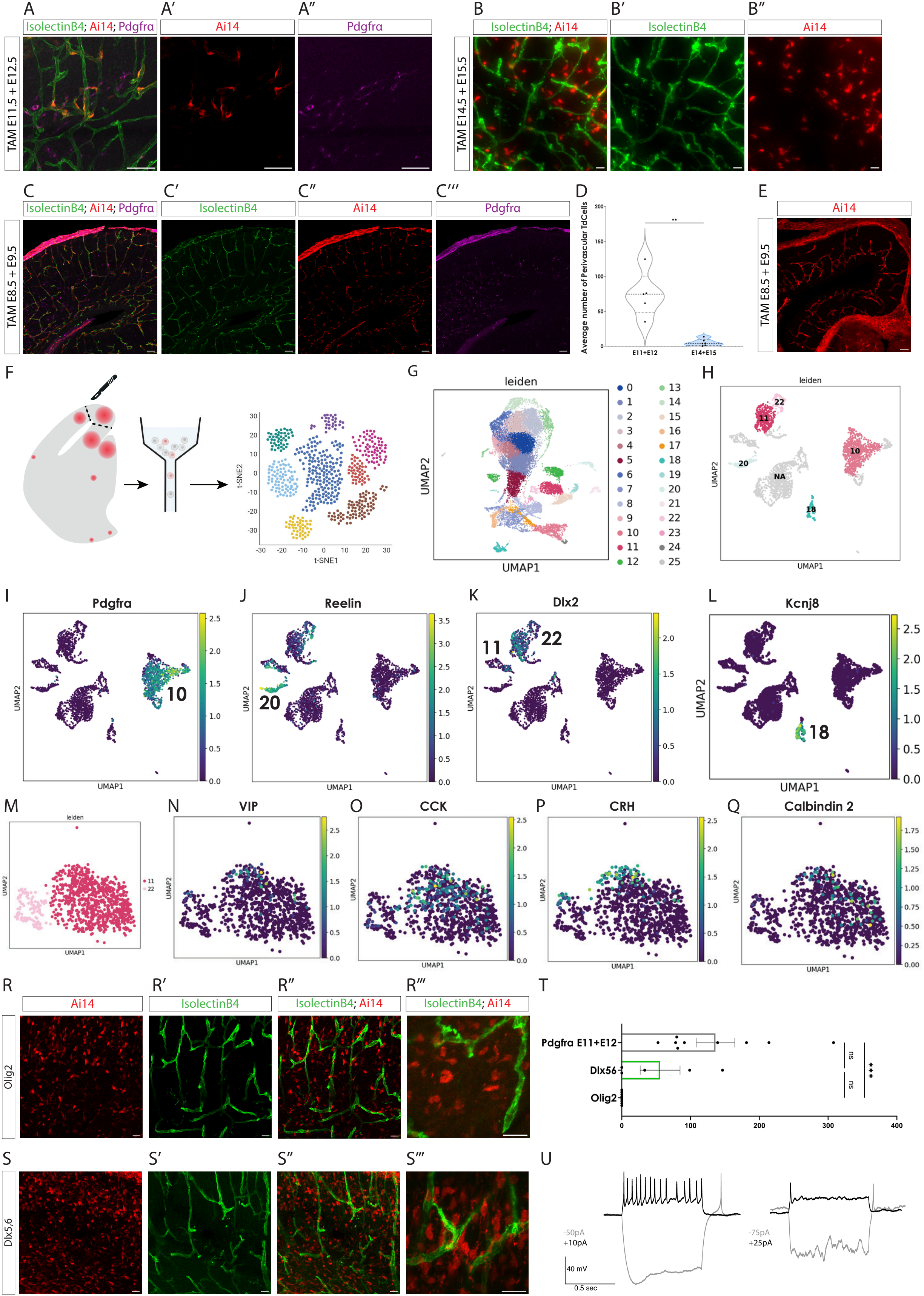
– Perivascular TdCells correspond to a population of GABAergic ventrally generated progenitor cells and immature neurons. (A-A’’) E18.5 PdgfrαCRE Ai14 tissue labeled with tamoxifen injection at E11.5+E12.5. The vasculature is labeled with isolectinB4 (in green), TdCells are labeled with Ai14 (in red) and Pdgfrα is stained in magenta. Scalebar: 50 µm. (B-B’’) E18.5 PdgfrαCRE Ai14 tissue labeled with tamoxifen injection at E14.5+E15.5. The vasculature is labeled with isolectinB4 (in green) and TdCells are labeled with Ai14 (in red). Scalebar: 20 µm. (C-C’’’) E18.5 PdgfrαCRE Ai14 tissue labeled with tamoxifen injection at E8.5+E9.5. The vasculature is labeled with isolectinB4 (in green), TdCells are labeled with Ai14 (in red) and Pdgfrα is stained in magenta. Scalebar: 50 µm. (D) Comparison between the number of perivascular TdCells found in the cortex of Pdgfrα E18.5 tissue that was labeled at E11.5+E12.5 (in gray) and E14.5+E15.5 (in light blue). **p=0.0085. (E) E15.5 cortex of a PdgfrαCRE Ai14 embryo labeled at E8.5+E9.5. In red the signal from the Ai14 TdCells labeled can be seen. Scalebar: 50 µm. (F) Visual representation of the area of tissue isolated to perform FACS and single-cell sequencing of both Ai positive and negative cells. (G) UMAP of the total population of cells isolated, colors depicting the different cell clusters identified by leiden clustering. (H) UMAP of the cells identified in the Ai positive samples only, with numbered and color highlights of the mainly expressed cell types of the sample. (I) Pdgfrα expression levels in the Ai positive sample. (J) Reelin expression levels in the Ai positive sample. (K) Dlx2 expression levels in the Ai positive sample. (L) Kcnj8 expression levels in the Ai positive sample. (M) UMAP of specific clusters of GABergic precursors identified amongst the Ai positive sample. (N) VIP expression levels in GABAergic clusters of Ai positive sample. (O) CCK expression levels in GABAergic clusters of Ai positive sample. (P) CRH expression levels in GABAergic clusters of Ai positive sample. (Q) Calbindin 2 expression levels in GABAergic clusters of Ai positive sample. (R-R’’) E18 Olig2Cre tissue with the vasculature labeled by isolectinB4 in green, and the TdCells labeled with Ai14 in red. Scalebar: 20 µm. (R’’’) Zoom in of E18 Olig2Cre tissue with the vasculature labeled by isolectinB4 in green, and the TdCells labeled with Ai14 in red. Scalebar: 10 µm. (S-S’’) E18 Dlx5,6Cre tissue with the vasculature labeled by isolectinB4 in green, and the TdCells labeled with Ai14 in red. Scalebar: 20 µm. (S’’’) Zoom in of E18 Dlx5,6Cre tissue with the vasculature labeled by isolectinB4 in green, and the TdCells labeled with Ai14 in red. Scalebar: 10 µm. (T) Comparison of the number of perivascular TdCells found in the cortex of PdgfrαCre (gray), Dlx5,6 (green) and Olig2 (red) per milimeter squared. ***p=0.0005. (U) Electrophysiological profiles of two perivascular TdCells patched.

We then focused on clusters 11 and 22 corresponding to cells of GABAergic identity (**Figure 2M**). In these clusters we have identified cells expressing VIP (**Figure 2N**), CCK (**Figure 2O**), CRH (**Figure 2P**) and calbindin (**Figure 2Q**). This analysis revealed that some interneurons with CGE identity are also originated from Pdgfrα lineage. This goes in line with studies reporting that ventral progenitors have the potential to generate interneurons or OPCs^12^. However, they invade the cortical plate unexpectedly early since the peak of CGE-derived interneurons is mid embryogenesis ^18,19^.

Since perivascular Tdcells are not immunoreactive for Pdgrα antibodies, at the stage E11.5 and E12.5, we hypothesized that the cell population giving rise to perivascular TdCells probably corresponds to a progenitor in which the Pdgrα gene is active but the Pdgrα protein is not translated, contrary to OPCs and leptomeningeal cells that maintain Pdgrα protein translation. We then hypothesized that perivascular TdCells are neither OPCs, neither leptomeningeal cells. We performed lineage tracing, using different Cre drivers, to investigate the original cell population generating perivascular cells. While using the mouse line *B6.129-Olig2tm1.1(cre)Wdr/J* (herein on referred as *Olig2Cre* mouse line), we did not detect the presence of Olig2-derived perivascular cells in the developing cortex, confirming that perivascular TdCells are not OPCs neither derived from them (**Figure 2R**, **2T**). *Dlx5* and *6* are a pair of related homeobox genes encoding transcription factors essential for interneuron specification but also expressed in Pdgfrα-derived NPs^15,20^. The analysis of embryonic brains at E18.5 from *Dlx5/6Cre-GFP* revealed that some perivascular TdCells derive from *Dlx5/6* lineage (**Figure 2S, 2T**). We then performed electrophysiology on perivascular TdCells localized interacting with BVs in hotspot locations. Current steps confirmed that some perivascular TdCells have the profile of neurons, and generating small action potentials (**Figure 2U**).

### Perivascular interneurons associate to a wide range of BVs and are not involved in vascular morphological remodeling

A closer morphological analysis on the main cortical hotspot for perivascular interneurons (**Figure 3A**) between E16.5 and E18.5, revealed that perivascular TdCells interact with BVs via the soma instead of with the growth cone processes as EG OPCs do (**Figure 3B-3B’’**). Since E11.5-E12.5 generated perivascular interneurons were localized in anatomically conserved hotspot localizations, these cells could potentially mediate specific regional BV remodeling. To further characterize the dynamics and morphological reorganization of BVs and perivascular interneurons, we performed a reconstruction of the TdTomato signal endogenously expressed by TdCells and quantified the percentage of BV coverage by these. We quantified a median of 44.5% of volume of the TdCells onto BVs in hotspots (**Figure 3C; 3E**) and only 6.0% in cold spots (**Figure 3D; 3E**). We hypothesized that this difference in BV coverage by perivascular interneurons would result from the recruitment of juxtavascular TdCells towards the BV core. To test this, we quantified the number of perivascular interneurons in neighboring juxtavascular regions in hotspots and cold spots (**Figure 2F**). We found an average of 854.5/mm^2^ of TdCells in cortical hotspot regions and an average of 19384/mm^2^ TdCells in cold spot regions, strengthening the possibility that perivascular Tdcells are recruited from local regions. Supporting this observation, analysis of several live cell imaging videos performed at the different developmental stages considered, did not allow spotting migration of perivascular interneurons from faraway regions, including the meninges, containing many recombined cells expressing TdTomato and including meningeal fibroblasts that display chain migration on BVs at early postnatal stages^21^ (**Supplemental Videos 3A-3C**). We also did not observe the migration of perivascular interneurons away from BV segments, revealing that they are intimately associated to BVs (**Supplemental Videos 3A-3C**).

**Figure 3.**
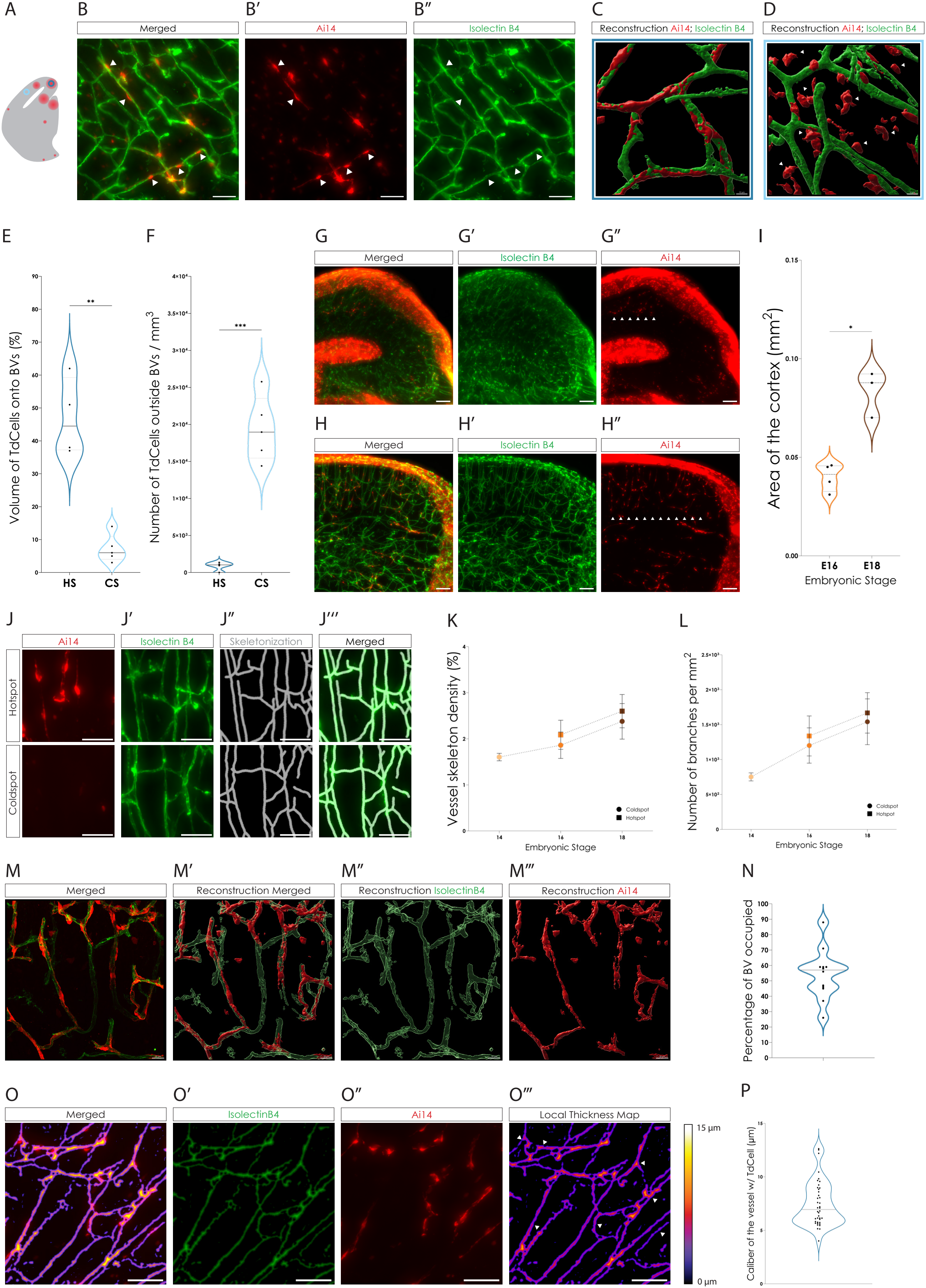
– Perivascular interneurons from the Pdgfrα lineage are not involved in blood vessel morphological remodeling. (A) Representation of the anatomical position of the main cortical hotspots for perivascular TdCells at E18.5. Dark blue circle indicates the position of the main cortical hotspot analyzed. The light blue circle indicates the position of the cold spot used in the subsequent analysis. (B-B’’’) Representative image showing the association of perivascular TdCells (red) to blood vessels (green) in the main cortical hotspot region. Scale bar: 50 µm. (C) Representative image of the reconstruction of signal showing the association of Td cells (red) to blood vessels (green) in the hotspot region. Scale bar: 10 µm. (D) Representative image of the reconstruction of the signal showing that in cold spot regions, the majority of TdCells do not have the soma interacting with blood vessels. (E) Graphical representation of the percentage of volume of the perivascular TdCells on blood vessels in the hotspot region (dark blue) and in the cold spot region (light blue). **p=0.0043. (F) Number of TdCells unbound to blood vessels in the hotspot region (dark blue) and in the cold spot region (light blue). ***p=0.0006. (G-G’’) Anatomical localization of the main cortical hotspot for perivascular TdCells (red) at E16.5. The green signal corresponds to blood vessels. The arrows indicate the size of the hotspot. Scale bar: 100 µm. (H-H’’) Anatomical localization of the main cortical hotspot for perivascular TdCells (red) at E18.5. The green signal corresponds to blood vessels. The arrows indicate the size of the hotspot. Scale bar: 100 µm. (I) Graphical representation of the area occupied by the hotspot of perivascular TdCells in the cortex at E16.5 (orange violin plot) and E18.5 (brown violin plot). *p=0.0102. (J) Top panel – Magnification of the hotspot region where individual TdCells (red) and blood vessels (green) are visible. Skeletonization (gray lines) is superposition on real blood vessels (green lines). Low panel – Magnification of the cold spot region where individual TdCells (red) and blood vessels (green) are visible. Skeletonization (gray lines) is superimposed on real blood vessels (green lines). Scale bar: 50 µm. (K) Changes in vessel skeleton density at the embryonic stages E14.5 (light orange), E16.5 (orange) and E18.5 (brown) in cold spots (circles) and hotspots (squares) for TdCells. (L) Changes in the number of branches per area in cold spots (circles) and hotspots (squares) at the embryonic stages E14.5 (light orange), E16.5 (orange) and E18.5 (brown). (M-M’’’) 3D reconstruction of vascular segments (green) and interacting perivascular TdCells (red) showing the extent of the blood vessel covered by perivascular TdCells. (N) Dispersion of the volume of the perivascular TdCell on the vascular segments. (O-O’’’) Representation of the types of blood vessels targeted by perivascular TdCells. Pseudocolor represent the caliber of the blood vessel. (P) Dispersion of the caliber of the blood vessels targeted by perivascular TdCells.

The size of the largest cortical hotspot region, defined by the number of vessels populated by at least 6 perivascular TdCells (**Figure 1H-1J’’’**) increased from E16.5 to E18.5 (**Figure 3G-3I**), suggesting a continuous recruitment of these cells from nearby regions. Perivascular TdCells were not observed proliferating, confirming their neuronal identity instead of pericytes or OPCs, two populations with proliferative potential (Spitzer et al., 2019; Payne et al., 2021) (**Supplemental Video 3D**). Also, the conserved small number of perivascular interneurons interacting with vascular segments suggests a highly selective and regulated recruitment. We then investigated if perivascular interneurons would be involved in regulating branch-specific vascular remodeling or contributing to changes in local vascular complexity. It has been shown that branching and vessel density is regulated by OPCs in the white matter in postnatal periods^7^. We investigated if perivascular interneurons could be related to this function at earlier stages, already during embryogenesis. To assess this, we traced the signal corresponding to all visible BVs stained with ILB4 in the cortical plate at E14.5, when cortical hotspots are still absent, and at E16.5 and E18.5, stages in which the formation of cortical hotspots for perivascular TdCells onsets and develops (**Figure 3J**). We quantified the vessel skeleton density across the three embryonic developmental stages, and we did not find significant changes between hotspot and cold spot regions (**Figure 3K**). We further analyzed the complexity of the vascular network across the three stages by quantifying the number of BV branches (**Figure 3L**). Again, we did not observe changes in the vascular complexity in hotspot *vs.* cold spot regions. We also confirmed that the number of tip cells involved in vascular sprouting is unchanged in hotspot and cold spots for perivascular TdCells (data not shown). We thus hypothesized that the presence of perivascular TdCells on vascular segments is unrelated to vascular morphological remodeling, notably branching or pruning. We then looked more closely at vascular segments populated by perivascular interneurons. Using reconstructions from immunofluorescence images, we observed that perivascular interneurons cover 62.25% of the surface of the BVs that they target (**Figure 3M-3N**). We finally focused on properties of BV segments that could explain the specific recruitment of TdCells in hotspots. We first measured the caliber of BVs targeted by perivascular interneurons (**Figure 3N-3O**). Perivascular TdCells interact with BVs exhibiting varied calibers, ranging from 4.0µm to 12.6µm, suggesting that the interaction with BVs is not caliber dependent. This strengthens the idea that perivascular TdCell-BV association is determined instead by a specialized endothelial or hemodynamic state.

### Perivascular interneurons interact with vascular segments exhibiting altered blood hemodynamics

We stained brain sections of E18.5 embryos with ILB4 and the red blood cell (RBC) marker Ly76/ Lymphocyte antigen 76 (Ter119) and performed volumetric reconstruction, to assess if BVs targeted by perivascular TdCells displayed active circulation (**Figure 4A-4A’’’**). 87% of the total BV segments (**Figure 4B**) and 93% of the BVs targeted by perivascular TdCells contain RBCs, indicating that perivascular TdCells target mainly lumenized BVs perfused by blood (**Figure 4C**). We noticed that RBCs are more compact inside BV segments in hotspot locations (**Figure 4D; 4F-4F’’’)** than in cold spot locations (**Figure 4E; 4G-4G’’’**). We performed a quantification of RBC spacing in hotspot and coldspot locations, and we found a 2-fold reduction in RBC spacing in BVs located in hotspots for perivascular TdCells (**Figure 4H**). We hypothesized that RBC compaction could be indicative of blood hemodynamic states compatible with stasis or clotting. Blood stasis can ultimately lead to clotting due to the local build-up of proteins participating in fibrinogen conversion into fibrin^22^. We hypothesized that blood arrest could also cause local hypoxia. We performed a readout of these two processes. We used a fibrin-specific antibody to detect the presence of fibrin clots that could explain slower or arrested circulation and RBC aggregation in cortical hotspots for perivascular TdCells. We detected a small number of BV segments (**Figure 4I**) immunopositive for fibrin in the cerebral cortex (**Figure 4J-4J’’’**). We quantified the number of BV segments that are fibrin-immunoreactive in the cortex at E18.5 that are also targeted by perivascular TdCells. We found that only 10% of BV segments immunopositive for fibrin are also targeted by perivascular TdCells (**Figure 4K**). These observations point to a perivascular TdCell recruitment to BVs with altered hemodynamics but not necessarily containing a blood clot. In addition, we performed electron microscopy (EM) to investigate the presence of intravascular modifications that could support local regulation of blood hemodynamics in vascular segments targeted by perivascular TdCells, including the presence of blood clots. We acquired EM images of BVs from cold spot (**Figure 4L-4M)** and hotspot locations (**Figure 4N-4Q)**. BVs outside hotspot locations are formed by smooth lining endothelial cells, while in hotspot regions, endothelial cells project finger-like protrusions into the BV lumen (**Figure 4O-4Q** see blue arrowheads). This endothelial cell morphology corresponds to a configuration of endothelial cells regulating vascular intraluminal flow and formation or dissolution of blood clots^23^. In some BV segments, we also found the presence of dense material compatible with fibrin accumulation/clot (**Figure 4N-4O**, see pink arrowhead). We then looked at the hypoxia build-up in BV segments localized in hotspot locations. To detect hypoxia, we injected pregnant females with pimonidazole, a compound that crosses the placenta and undergoes a biochemical reduction process in cells with low oxygen levels^24^. We quantified the intensity of pimonidazole labeled proteins using an IgG1 antibody^25^. Interestingly, pimonidazole immunoreactivity was only detected at the level of BVs, revealing that while some BVs are hypoxic, the oxygen tension in the remaining tissue is not altered (**Figure 4R**-**4R’’’**). We investigated if higher pimonidazole-immunoreactive BV segments were preferentially targeted by perivascular TdCells. We found that 38% of BV segments targeted by perivascular TdCells are immunopositive for hypoxia. We complemented this analysis by performing immunostainings of HIF1α, a marker of hypoxia. Under normal oxygen tension, HIF1α is quickly degraded^26^. When cellular oxygen drops, HIF1α stabilizes forming a stable complex^26^.

**Figure 4.**
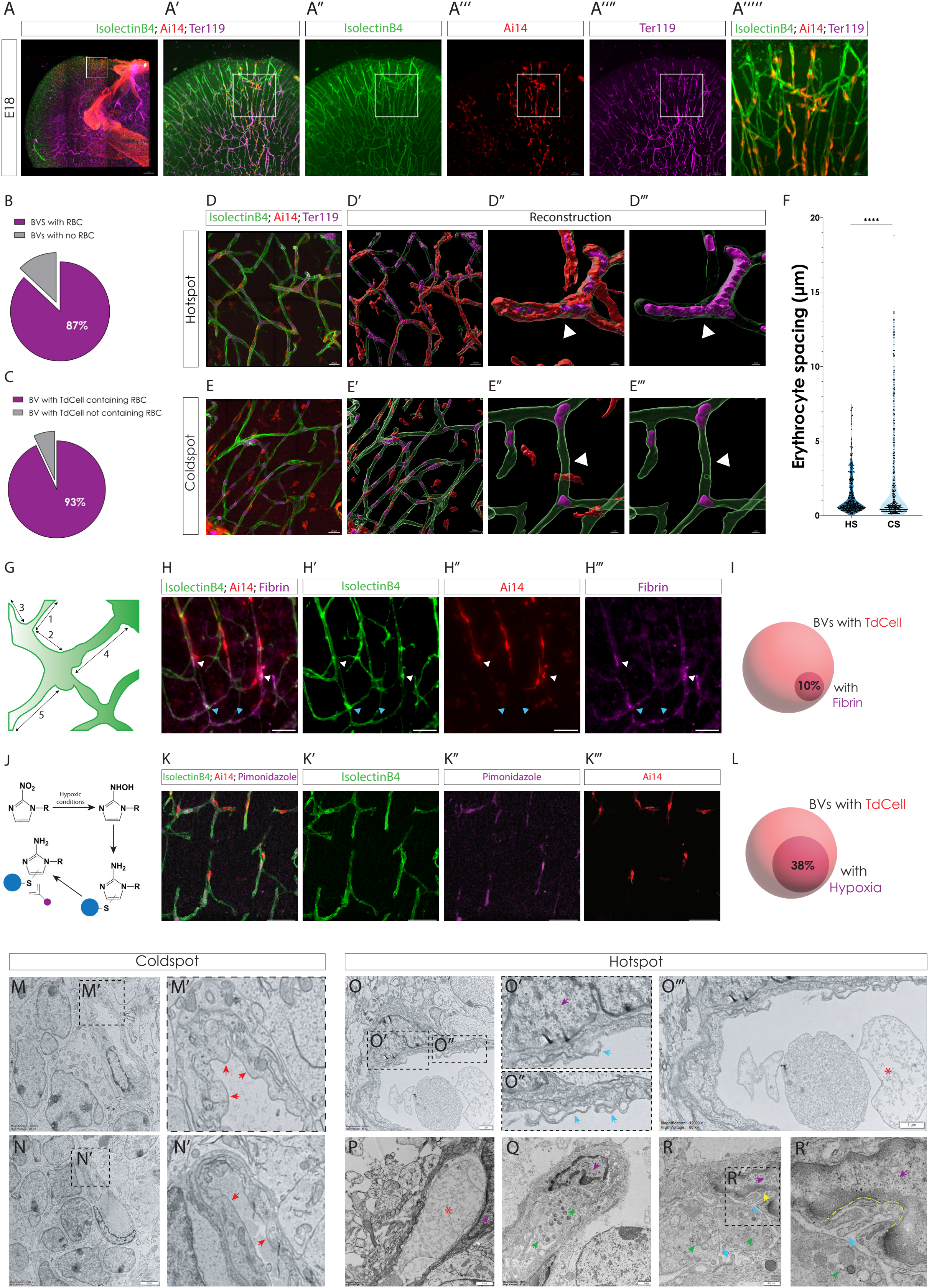
– Perivascular interneurons from the Pdgfrα lineage associate with blood vessels with compromised hemodynamics. (A – A’’’) 3D image of a hotspot region from a cleared E18.5 embryonic brain where perivascular TdCells (red) target blood vessels (green) containing blood components including red blood cells (purple). (B) Fraction of perfused blood vessels in hotspot regions. (C) Fraction of perfused blood vessels targeted by perivascular TdCells. (D) Close up of a hotspot region. Scale bar: 20 µm. (D’-D’’’) Reconstruction local blood vessels (green signal) showing a perivascular TdCell (red, indicated by the white arrowhead) on top of a vessel containing an accumulation of red blood cells (purple signal) Scale bar: 20 µm. (E) Close up of a coldspot region. Scale bar: 20 µm. (E’-E’’’) Reconstruction of blood vessels (green signal) showing well separated red blood cells (purple signal) and the soma of TdCells (red signal) localized far the blood vessel. Scale bar: 20 µm. (F) Quantification of the erythrocyte spacing in blood vessels from hotspots (dark blue violin plot) and from cold spots (light blue violin plot). ****p<0.0001. (G) Scheme of a vascular network with indication of how vascular segments for analysis are identified. (H-H’’’) Hotspot region for perivascular TdCells (red) showing fibrin depositions (purple) on blood vessels (green). White arrowheads show locations of fibrin accumulation on blood vessels targeted by perivascular TdCells. Blue arrowheads show locations of fibrin accumulation on blood vessels not targeted by perivascular TdCells. Scale bar: 50 µm (I) Fraction of blood vessels targeted by perivascular TdCells that also contain fibrin depositions. (J) Molecular formula and visualization of pimonidazole. (K-K’’’) Blood vessels showing pimonidazole signal (purple). Scale bar: 50 µm. (L) Fraction of blood vessels targeted by perivascular TdCells that are also positive for the hypoxia marker pimonidazole. (M; N) Electron microscopy image showing a blood vessels in a cold spot region. (M’; N’) Detail of the inner side of the blood vessels where red arrows indicate the smooth lining of endothelial cells. (O) Blood vessel in a hotspot region. (O’– O’’) Detail of the inner part of the blood vessel where endothelial cells show finger-like protrusions (indicated by blue arrows) spanning inside the blood vessel lumen). (P-Q) Blood vessel showing an accumulation of fibrin (orange asterisk). The position of the perivascular TdCell is indicated by the purple arrow. (R) Blood vessel in a hotspot region showing the accumulation of granulocytes (green arrows). The purple arrow shows the localization of the nucleus of the perivascular TdCell. (S) Contact between the perivascular TdCells and the underlying endothelial cell. (S’-S’’) Increasing magnifications of the contact area. Green arrow – granulocytes; blue arrow – endothelial cell projecting finger-like protrusions inside the blood vessel lumen; purple arrow – nucleus of the perivascular TdCell.

### Perivascular interneurons respond to altered hemodynamics and improve blood circulation

Our observation that perivascular interneurons are not exclusively associated with BVs exhibiting RBC accumulation, hypoxia, or fibrin depositions, suggest that potentially, perivascular interneurons could have a role in dynamically modulating blood flow. We used several experimental paradigms to test this hypothesis. First, we used a strategy of genetic cell ablation validated and used in a previous study from the laboratory (Lepiemme et al., 2022) (**Figure 5A**). We induced the expression of diphteria toxin subunit A (DTA) in perivascular TdCells born between E11.5 and E12.5. For this, we injected pregnant females with tamoxifen at this stage to induce Cre-dependent DTA expression in embryos carrying one copy of DTA *(B6.129P2-Gt(Rosa)26Sortm1(DTA)Lky/J,* herein on referred as DTA induced mouse line or DTAi)^3^. We verified if our strategy was robust to significantly decrease the number of perivascular TdCells in the cerebral cortex. Our quantification revealed a 10-fold reduction in the number of perivascular TdCells in the cortex of the DTAi embryos (**Figure 5B**). Since this strategy was highly effective in reducing the number of perivascular interneurons, we then quantified the area of fibrin-containing vascular segments normalized by the total cortical area, in DTAi embryos and in DTA littermates (**Figure 5C-5D**). We opted for comparing the area of fibrin-immunopositive BVs instead of the number of fibrin-immunoreactive BV segments, since in DTA embryos, the delimitation of perivascular cells in hotspot areas cannot accurately be achieved due to the lack of expression of TdTomato. We found significant differences in the cortical area of vascular fibrin accumulation in DTAi embryos (2.5-fold increase) (**Figure 5E**). These results suggest that perivascular interneuron association to BVs counteracts blood clotting. We analyzed if BVs in the expected anatomical hotspot location in the brain of DTAi embryos also presented accumulations of RBCs (**Figure 5F-5G**). We found a 1.8-fold reduction in the spacing in RBCs in the DTAi condition (**Figure 5H)**. The number of BV segments immunoreactive for fibrin in hotspot locations in E18.5 embryos is approximately 5-fold less than the number of BV segments with RBC accumulation, suggesting that fibrin accumulation is a very rare event even in the absence of perivascular interneurons and even in the tissue from DTAi embryos (**Figure 5I**).

**Figure 5.**
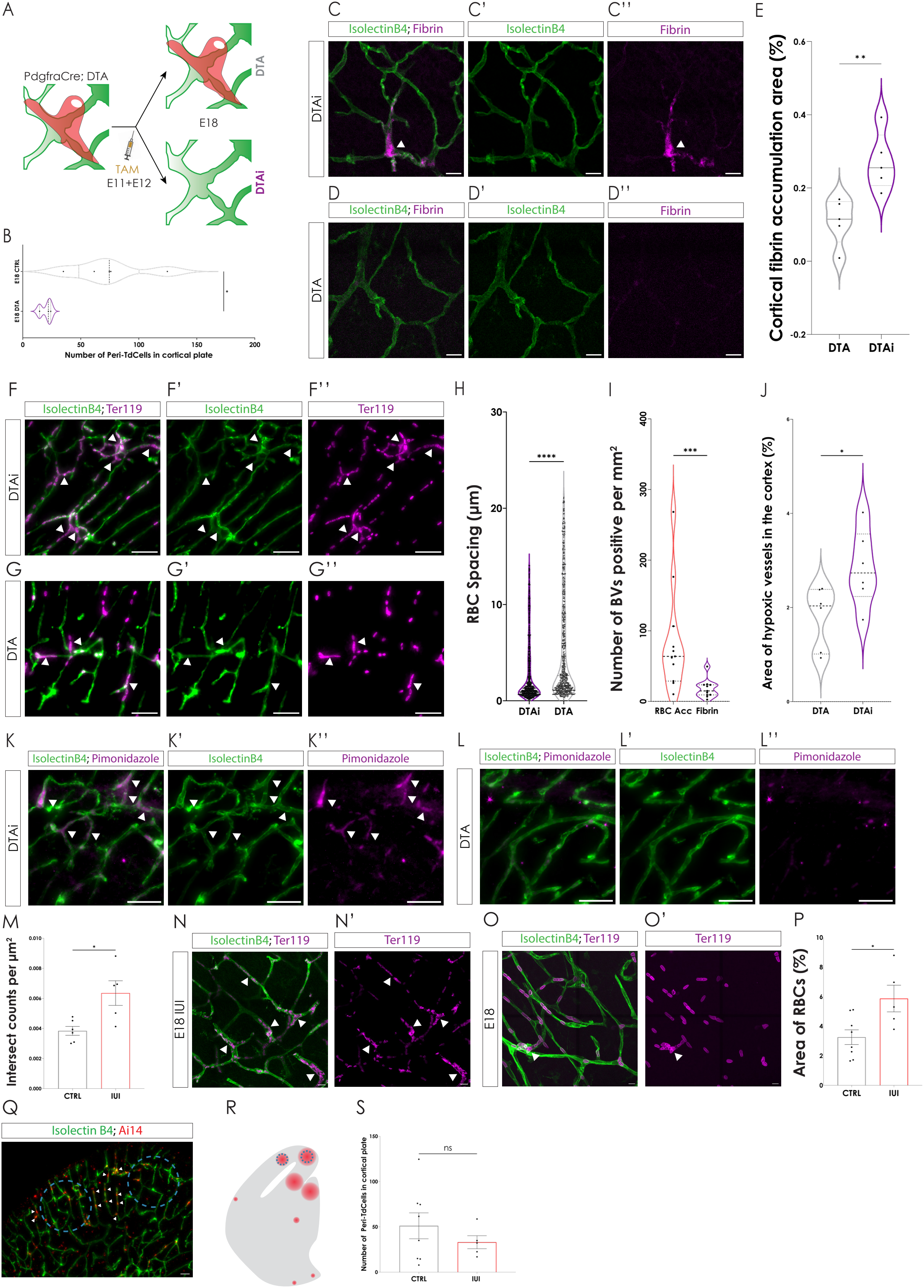
– Perivascular interneurons respond to altered hemodynamics and improve blood circulation. (A) Schematic representation of the DTA model, in which cells expressing Pdgfrα are ablated upon tamoxifen injection. (B) Quantification of the number of perivascular TdCells found between the control PdgfrαCreERT Ai14 model, and the DTA model. *p =0.0192. (C-C’’) DTA induced tissue with labeled vascular network with IsolectinB4 in green and Fibrin immunoreactivity in magenta, highlighted also with the white arrowhead. Scale bar: 50 µm. (D-D’’) DTA control tissue with labeled vascular network with IsolectinB4 in green and Fibrin immunoreactivity in magenta. Scale bar: 50 µm. (E) Quantification of the percentage of area immunoreactive for Fibrin found in the cortex of both DTA induced and DTA control brains. **p=0.0077. (F-F’’) DTA induced tissue with labeled vascular network with IsolectinB4 in green and RBCs labeled with Ter119 in magenta. Accumulation areas are highlighted with white arrowheads. Scalebar: 50 µm. (G-G’’) DTA control tissue with labeled vascular network with IsolectinB4 in green and RBCs labeled with Ter119 in magenta. Accumulation areas are highlighted with white arrowheads. Scalebar: 50 µm. (H) Quantification of the spacing between consecutive individual RBCs within vascular vessel segments. In purple is the data dispersion of measurements within DTA induced tissue. In gray is the data dispersion of measurements within DTA control tissue. ****p<0.0001. (I) Comparison between the number of vascular vessel segments that have either RBC accumulation (in red) or Fibrin accumulation (in purple) in the cortex of DTA induced tissue. ***p=0.0003. (J) Comparison of the percentage of area of hypoxia immunoreactivity between DTA control and DTA induced brain cortices. *p=0.0352. (K-K’’) DTA induced tissue with labeled vascular network with IsolectinB4 in green and Hypoxia immunoreactivity (by pimonidazole reaction) in magenta. Areas of concentrated signal are highlighted with white arrowheads. Scalebar: 50 µm. (L-L’’) DTA control tissue with labeled vascular network with IsolectinB4 in green and Hypoxia immunoreactivity (by pimonidazole reaction) in magenta. Scalebar: 50 µm. (M) Comparison of the number of intersection points between the Vascular fluorescent signal, and an organized mesh of 50 µm distance cells. This is a proxy for the complexity of the vascular network analyzed. In gray is the PdgfrαCre Ai14 ctrl data, and in red is the IUI data. *p=0.0339. (N-N’) IUI E18 tissue with labeled vascular network with IsolectinB4 in green and RBCs with Ter119 in magenta. Areas of accumulation are highlighted with white arrowheads. Scalebar: 20 µm. (O-O’) E18 tissue with labeled vascular network with IsolectinB4 in green and RBCs with Ter119 in magenta. Areas of accumulation are highlighted with white arrowheads. Scalebar: 20 µm. (P) Comparison between the percentage of area occupied by RBCs in the cortex of both control (in gray) and IUI (in red) animals. *p=0.0414. (Q) Tissue from IUI brain with vasculature labeled with IsolectinB4 in green, and the TdCells labeled with Ai14 in red. The blue dashed circumferences highlight the expected areas of Hotspot usually found in non IUI tissue, while the white arrows highlight the location of the disorganized perivascular TdCells found in this model. Scalebar: 50 µm. (R) Visual representation of the expected Hotspot locations for E18 embryos labeled at E11+E12 with the tamoxifen injection. In gray is a representation of a coronal, caudal, E18 left hemisphere of the brain. In red the probability of perivascular TdCells to be found, and in blue dotted circles the same hostspot locations highlighted in Figure Q. (S) Comparison of the number of perivascular TdCells found in the cortical plate between control (in gray) and IUI (in red) brains.

We then injected pimonidazole in pregnant females to analyze intravascular hypoxia in BVs from DTA and DTAi embryos (**Figure 5J-5L**). As expected, and along with the observations that blood flow is decreased in DTAi embryos, as denoted by the increased RBC accumulation, we found a significant 1.6-fold increase in pimonidazole immunoreactive vascular area in DTAi embryos (**Figure 5J).**

We then asked what the triggers for RBC accumulation and hypoxia in hotspot locations would be. We hypothesize that tissue remodeling and increased vascular network complexity could result in blood flow stalling, inducing RBC accumulation and subsequent hypoxia. These changes in tissue dynamics and vascular complexity would impose constraints on the vascular network and in blood flow. We first ruled out that blood clots or RBC accumulations would result from local overt physical injury in those vascular segments. We performed 3D imaging in cleared embryonic brains during formation and growth of cortical hotspots for perivascular interneurons at E18.5. We labeled perivascular interneurons, BVs and RBCs. From our inspection of the hotspot regions, we did not observe any overt physical damage neither extravasation of blood with the spillage of blood components including RBCs (**Supplementary video 5A**).

After confirming that intraventricular pressure changed the biophysical properties in the developing cortex, we performed an *in vivo* experiment on pregnant females at the gestational days E14.5 or E15.5, previously injected with tamoxifen at E11.5 and E12.5, to label perivascular interneurons. We filled the ventricles of Ai^+^ embryos with 6 µL of saline solution, a volume that is sufficient to fill the entire ventricular cavities, double intraventricular pressure, without compromising embryo’s survival^27^. We first employed a Fiji macro programed *in house* to assess differences in vascular complexity in the cortex of *in utero* injected and non-injected embryos between E16.5 and E18.5 (**Figure 5M**). We defined complexity as the amount of image information overlapping with a structured mesh of 50um. We quantified an increase of 1.7-fold intersections in the cortex of IUI embryos, revealing higher complexity of the vascular network once subjected to mechanical stress. We then hypothesized that this more convoluted vascular network would exhibit more blood stasis. We performed an immunostaining of RBCs and quantified the percentage of cortical area occupied by the signal. We observed 1.8-fold increase in RBC signal (**Figure 5P**) in IUI embryos. As visible in the images, RBCs are more compact in the cortical tissue from IUI embryos (**Figure 5N-5O**, see white arrowheads). Interestingly, we found that in the cortex of these embryos, the expected cortical hotspots are smaller and less organized (**Figure 5Q-Figure 5R**), while the total number of perivascular interneurons remained constant (**Figure 5S**). Altogether, these results suggest that perivascular interneurons are mobilized from precise and specific anatomical regions to interact broadly with a stressed vascular network.

## Conclusion

The emergence of functional neuronal circuits has classically been viewed as the ultimate purpose of neuronal migration. Here, we reveal that migrating interneurons contribute to the physiology of the developing brain well before their integration into neuronal circuits, by participating in the maintenance of vascular homeostasis. Remarkably, the developing vascular network appears to use the migratory plasticity of immature interneurons to solve the haemodynamic challenges associated with brain growth. This reciprocal adaptation introduces a previously unrecognized dimension of corticogenesis, whereby local physiological demands of one developing network influence the cellular architecture of another. The possibility that transient vascular demands leave a lasting imprint on neuronal organization opens new perspectives on the developmental origins of cortical architecture and its vulnerability to early vascular disturbances. Our findings thus position neurovascular partnerships not simply as a consequence of brain maturation, but as a fundamental component of its construction.

## Material and Methods

Key Resource Table.

| **Reagent of Resource** | **Source** | **Identifier** |
|---|---|---|
| Primary Antibodies |  |  |
| Ly76 / Ter119 Antibody | LS Bio (Vector Labs) | LS-C770069 |
| Fibrin, Clone 59D8 | Merck Millipore | MAB S2155 |
| PLVAP (E3X9D) | Cell Signaling Technology | 64266SF |
| MAb1 (clone 11.23.22.r) | Hypoxyprobe | HP1-100Kit |
| HIF-1a | Cell Signaling Technology | 36169T |
| Pdgfrα | Novus Biologicals | NBP1-43350PECY55 |
| Claudin-5 | Synaptic Systems | 482 005 |
| RFP | Rockland | 600-901-379 |
| Fluorescent Dyes |  |  |
| Isolectin GS-IB<sub>4</sub> From *Griffonia simplicifolia*, Alexa Fluor™ 647 Conjugate | Thermo Scientific | I32450 |
| Isolectin GS-IB<sub>4</sub> From *Griffonia simplicifolia*, Alexa Fluor™ 488 Conjugate | Thermo Scientific | I21411 |
| Secondary Antibodies |  |  |
| Donkey anti-Rat IgG (H+L) Highly Cross-Adsorbed Secondary Antibody, Alexa Fluor™ 647 | Thermo Scientific | A78947 |
| Donkey anti Rat IgG (H+L) Highly Cross Adsorbed Secondary Antibody, Alexa Fluor 488 | Thermo Scientific | A-21208 |
| Donkey anti Rabbit IgG (H+L) Highly Cross Adsorbed Secondary Antibody, Alexa Fluor 647 | Thermo Scientific | A-31573 |
| Donkey anti-Rabbit IgG (H+L) Highly Cross-Adsorbed Secondary Antibody, Alexa Fluor 555 | Thermo Scientific | A-31572 |
| Donkey anti Rabbit IgG (H+L) Secondary Antibody, Alexa Fluor 488, Invitrogen | Thermo Scientific | A-21206 |
| Donkey anti Goat IgG (H+L) Cross Adsorbed Secondary Antibody, Alexa Fluor 555 | Thermo Scientific | A-21432 |
| Donkey anti-Goat IgG (H+L) Cross-Adsorbed Secondary Antibody, Alexa Fluor 488 | Thermo Scientific | A-11055 |
| Alexa Fluor® 647-AffiniPure Donkey Anti-Goat IgG (H+L) | Jackson ImmunoResearch | 705-605-003 |
| Invitrogen Donkey anti-Chicken IgY (H+L) Highly Cross Adsorbed Secondary Antibody, Alexa Fluor™ 555 | Thermo Scientific | A78949 |
| Donkey anti-Chicken IgY (H+L) Highly Cross Adsorbed Secondary Antibody, Alexa Fluor™ 647 | Thermo Scientific | A78952 |
| Donkey anti-Chicken IgY (H+L) Highly Cross Adsorbed Secondary Antibody, Alexa Fluor™ 488 | Thermo Scientific | A78948 |
| Reagents for Cell Culture |  |  |
| Mouse on mouse fluorescein kit | Bio-connect | FMK-2201 |
| B-27<sup>TM</sup> Supplement (50X), serum free | ThermoFisher Scientific | 17504044 |
| Neurobasal Medium | ThermoFisher Scientific | 21103049 |
| N-2 Supplement | ThermoFisher Scientific | 17502048 |
| Low Melting Agarose | ThermoFisher Scientific | 16520050 |
| Penicilin/Streptomycin | ThermoFisher Scientific | 15140122 |
| L-Glutamine | ThermoFisher Scientific | A2916801 |
| Matrigel Cell Culture Matrix | Merck | CLS354234 |
| Lab Supplies |  |  |
| Millicell 6-Well Hydrophilic PTFE Cell Culture Insert, 30 mm, 0.4 um Pore Size | EMD Millipore | PICM0RG50 |
| (Case of 200) 35 mm Dish, No. 0 Uncoated Coverslip, 20 mm Glass Diameter | MatTek Corporation | P35G-0-20-C |
| Chemicals |  |  |
| Pimonidazole | Merck | N1165-10MG |
| Tamoxifen | Sigma-Aldrich | T2859-1G |
| Paraformaldehyde, 16% w/v aq. soln., methanol free | Thermo Scientific | 043368.9M |
| Glutaraldehyde Solution | Electron Microscopy Sciences | G5882 |
| Formaldehyde | Sigma Aldrich | 47608 |
| Osmium tetroxide solution | Sigma Aldrich | 208868 |
| Potassium Ferricyanide | Sigma Aldrich | 702587 |
| Glycid ether 100 | SERVA | 21045.02 |
| Uranyl Acetate | MERCK | 173495 |
| Lead (II) Acetate | MERCK | 215902 |
| Gelatin | Merck | G9391 |
| Fish Gelatin | Merck | G7041 |
| Aurion BSA-c | Aurion | 900-022 |
| Methyl cellulose | Merck | M0512 |
| Citrate-dextrose solution (ACD) | Santa Cruz Biotechnology | sc-214744 |
| Methanol | Merck | 1.06009.2500 |
| Dichloromenthane | Sigma Aldrich | 5895810250 |
| Gelatin | VWR | 24360.233 |
| Triton X-100 | SIGMA | x100-500ml |
| Thimerosal | Gerbu | 1031/USP35 |
| Saponin | SIGMA | S7900 |
| Dibenzylether | SIGMA ALdrich | 108014 |
| Transgenic mouse lines |  |  |
| *B6.129S-Pdgfratm1.1(cre/ERT2)Blh/J* | Jackson’s laboratories | 032770 |
| *B6.Cg-Gt(ROSA)26Sortm14(CAG-tdTomato)Hze/J* | Jackson’s laboratories | 007914 |
| *B6.129P2-Gt(Rosa)26Sortm1(DTA)Lky/J* | Jackson’s laboratories | 009669 |
| *B6.129-Olig2tm1.1(cre)Wdr/J* | Jackson’s laboratories | 025567 |
| *Dlx5/6-Cre-IRES-EGFP* | Jackson’s laboratories | 023724 |
| B6;CBA-Tg(Sox10-cre)1Wdr/J | Jackson’s laboratories | 025807 |
| Softwares and Algorithms |  |  |
| Fiji-Image J (mTrackJ) | Image Analysis Software | https://imagej.nih.gov/ij/ |
| GraphPad Prism 10 | GraphPad Software | https://imagescience.org/meijering/software/mtrackj/ |
| Zotero | Bibliographic References Software | https://zbib.org/ |

## CONTACT FOR REAGENT AND RESOURCE SHARING

Further information and requests for reagents may be directed to and will be fulfilled by the Lead Contact.

## EXPERIMENTAL MODEL AND SUBJECT DETAILS

### Mouse genetics

All mice were handled according to the ethical guidelines and experiments were approved by the Animal Ethics Committee of Utrecht University and the Dutch Central Authority for Scientific Procedures on Animals (CCD) and were conducted in agreement with the Dutch law (Wet op de Dierproeven, 2014) and European regulations (Guideline 86/609/EEC).

All mouse models were maintained in Bl6 c57 genetic background. All the transgenic mouse models used in the study were purchased from The Jackson Laboratory. Both embryo and pup males and females were used for all analyses (see Key Resource Table).

## METHODS DETAILS

### Organotypic slice culture from embryo brains and time-lapse recordings

For a detailed protocol of organotypic brain slice culture experiment, please refer to^28^. Briefly, heads from E13.5 or E16.5 embryos were harvested in ice-cold HBSS containing Ca2+ and Mg2+ and embedded in 4% low-melting agarose diluted in HBSS. Brains were cut into 300μm coronal slices using a Leica VT1000S vibratome set with the following parameters: section thickness: 300 μm; speed: 3; frequency: 3. Slices were immediately harvested on 0.4μm Millicell culture inserts placed on MatTek dishes filled with Neurobasal medium supplemented with B27 containing vitamin A (2%), penicillin/streptomycin (1%) and L-glutamine (1%) (NBM) and N-2 Supplement (1%). To stain blood vessels, 2μl of isolectinB4 was added per slice. Slices were kept in a humidified incubator saturated with 5% CO2 for maximum 4h before time-lapse recording. For the analysis of Pdgfrα lineage migration, recordings were performed for at least 5h using an epifluorescence microscope from Leica the Thunder Imager, using a long distance 20x objective. Acquisitions were obtained each 15 min with an average of 5 z-steps. For experiments using blood, droplets of Matrigel containing whole blood or blood fractions prepared in 10% of Neurobasal Medium Supplemented (50:50), were placed on top of organotypic brain slices 1h-2h before the onset of the live cell imaging video recording.

For all the experiments, the dishes were maintained at 37°C in a humidified chamber saturated with 5% CO_2_. These experiments were conducted in a confocal microscope from Zeiss, the LSM980 microscope with a multiphoton component, acquired with a long working distance 10x objective.

### Collection of blood fractions

We collected blood from E18.5 embryos used to prepare acute organotypic brain slices, after decapitation. The blood was immediately mixed with 10% of Acid Citrate Dextrose Solution (ACD). The tubes were centrifuged at 3,000 rpm, for 10 min, at room temperature to avoid platelet activation.

### Tamoxifen Preparation

Tamoxifen was diluted in 90% of sterile corn oil and 10% ethanol 100%. The mixture was sonicated for XXX min and kept at 37 °C and vortexed regularly until full solubilization of the powder.

### Tamoxifen intraperitoneal (i.p) injection

Double I.p. injections of Tamoxifen (20mg/mL) were performed at different developmental stages to label early and late cohorts of Pdgrα-derived cells in E8.5 and E9.5 or E11.5 and E12.5, or E14.5 and E15.5 pregnant females. Embryonic brains were collected at E14.5, E16.5 and E18.5 and prepared as detailed in the following paragraph.

### Tissue clearing

A combination of the iDISCO^29^and 3DISCO protocols^30,31^ was used for the staining. This approach was chosen because the staining of Isolectin GS-IB4 was incompatible with the immunostaining component of the iDISCO protocol and the clearing part of the 3DISCO protocol was also unsuitable when using Isolectin GS-IB4.

- **Tissue preparation.** Each sample (E14.5, E16.5 and E18.5 PdgfrαCre; Ai14^+^ embryos were initially dehydrated with Methanol (MeOH) in 6 steps with a gradual increase of MeOH percentage (from 20%, 40%, 60% and 80%) and finishing with two washes in 100% MeOH. Each step lasted 30 minutes and was done in a rotator at room temperature (RT) at 20 rotations per minute (rpm). Next, the samples were immersed in 33% MeOH and 66% dichloromethane (DCM) overnight (ON) in a rotator at RT, set at 20 rpm, for lipid removal. Subsequently, the samples were washed 2 times for 30 min in 100% MeOH and then rehydrated with gradually decreased MeOH percentage (starting from 80%, 60%, 40%, and 20% MeOH) at RT for 30 minutes. Subsequently, the samples were immersed in Phosphate Buffered Saline (PBS) for 30 minutes. Hereafter the samples were incubated ON in blocking buffer (PBSGT) consisting of 1x PBS with 0.2% gelatin, 0.5% Triton-X-100, and 0.01% Thimerosal on a horizontal shaker set at 70 rpm at 37°C.
- **Immunostaining.** Samples were incubated at 37°C on a horizontal shaker set at 70 rpm in a 1.5 ml Eppendorf tube containing 1.5 ml PBSGT, 0.1% saponin, and primary antibody for 7 days, rabbit anti RFP (1:1000) and rat anti Ter199 (1:1000). The antibody mix was filtered, using a 0.2 µm filter. The Eppendorf tube was placed horizontally in a rack to maximize sample movement within the tube. Samples were washed 6 times for >1h at RT in a 15ml Falcon tube containing PBSGT on a rotator set at 20 rpm. Next, samples were incubated at 37°C for 6 days on a horizontal shaker set at 70 RPM in a 1.5 ml Eppendorf tube containing 1.5 ml PBSGT, 0.1% saponin and secondary antibody protected from the light from this point onwards. Antibodies used were 568 donkey anti-rat (1:750) and 488 donkey anti-rabbit (1:750). Also, the dye Isolectin GS-IB4 conjugate to Alexa Fluor™ 647 (1:1000) was added to stain blood vessels. The antibody mix was filtered, using a 0.2 µm filter. The Eppendorf tube was placed horizontally in a rack to maximize sample movement within the tube. Next, samples were washed 6 times for 1 h, at RT in a 15 ml Falcon tube containing PBSGT on a rotator set at 20 rpm.
- **Clearing**. In order to clear the samples, they were fist dehydrated, using a series of 20%, 40%, 60%, 80% and 2 times 100% MeOH, each step for 1h at RT. Samples then were placed in 66% DCM and 33%MeOH for 3h at RT, followed by 2 washes in 100% DCM for 15 min at RT. After removing lipids with Dichloromethane (DCM), clearing was finalized by incubation in Dibenzylether (DBE). For clearing, tissue samples were placed in 100% DBE overnight at RT. Samples were stored in 100% DBE at RT until imaging.
- **Imaging.** Samples were imaged with an Ultramicroscope Blaze (Miltenyi Biotec) light-sheet microscope equipped with Neo sCMOS camera (2048 × 2048 pixels, 6.5 x 6.5 µm pixel size) and controlled with Imspector software (v8.0.3). Imaging was performed using a 4x numeric aperture (NA) 0.35 MI PLAN objective lens with a dipping cap for organic solvents and 1 x post magnifier zoom, resulting in a total magnification of 4x and an effective pixel size of 1.62 µm in specimen plane. The light sheet was generated with a sheet NA of 0.061 (corresponding to an estimated sheet thickness of 6.0 µm), image stacks were acquired with a z-step of 3 µm, resulting in a voxel size of 1.62 × 1.62 × 3 µm³. Also, images were taken with using a 12x numeric aperture (NA) 0.53 MI PLAN objective lens with a dipping cap for organic solvents and 1 x post magnifier zoom, resulting in a total magnification of 12x and an effective pixel size of 0.54 µm in specimen plane. The light sheet was generated with a sheet NA of 0.061 (corresponding to an estimated sheet thickness of 6.0 µm), image stacks were acquired with a z-step of 3 µm, resulting in a voxel size of 0.54 × 54 × 3 µm³. All imaging was done using single-sided illumination, with Acquisition Mode Fast Tiling Scan with a scaling of 2.0. A white light superK Fianium laser FIU-15 (NKT Photonics) at 62% power was used in combinations with the following filters: 1) Ex560/40, EM 620/60 (for Alexa 568) 2) Ex630/30, EM 680/30 (for Alexa 647) 3) EX 785/25, EM 805LP. After image acquisition, the tilled scans were instantly stitched, destriped and converted in Imaris images using MACS iQ View – 3D Large Volume software (v1.2.0).

### Ultrastructural Analysis with Resin Electron Microscopy

80µm vibratome slices from mouse brain were fixed in half-strength Karnovsky’s fixative (2.5% glutaraldehyde and 2% formaldehyde in 0.1 M PHEM buffer (pH 7.4) for 2h at RT. Slices were rinsed thoroughly with 0.1 M PHEM buffer and stored in 1% formaldehyde at 4°C until processing. Samples were post-fixed in 1% osmium tetroxide (OsO₄) and 1.5% potassium ferricyanide in 0.1 M phosphate buffer (pH 7.4) for 2h at RT. Dehydration was performed through a graded acetone series (70% ON; 90% for 15 min; 96% for 15 min; and 100% for 3×30 minutes) before embedding in Epon resin. Ultrathin sections (70 nm) were cut using a Leica Ultracut UCT ultramicrotome, collected on Formvar– and carbon-coated TEM grids (Cell Microscopy Core, UMC Utrecht), and stained with uranyl acetate and lead citrate using an automated Leica EM AC20 system. Micrographs were acquired using a JEOL JEM-1011 transmission electron microscope equipped with a Veleta CCD camera (EMSIS, Münster, Germany). Image processing and analysis were conducted using Fiji^32^.

### Ultrastructural Localization via Immuno-Electron Microscopy

80 µm vibratome slices from mouse brain were fixed in either 4% paraformaldehyde (PFA) or 2% PFA with 0.2% glutaraldehyde in 0.1 M PHEM buffer for 2h at RT. After three washes in PBS, residual free aldehydes were quenched with 0.15% glycine in PBS for 10 min. Sections were infiltrated with 12% (w/v) gelatin in PBS for 10 min at 37°C and allowed to solidify between two glass slides on ice for 30 min. Solidified samples were trimmed into small blocks and cryoprotected in 2.3M sucrose ON at 4°C. Specimen blocks were cut and mounted on aluminum pins and plunged into liquid nitrogen. Ultrathin cryosections (80 nm) were cut at −110°C using a diamond knife (DiATOME) on a Leica EM UC7/FC7 ultracryomicrotome. Sections were picked up using a 1:1 mixture of 2.3 M sucrose and 1.8% (w/v) methylcellulose and transferred to Formvar– and carbon-coated TEM grids. To prepare for immunolabeling, grids were incubated in PBS at 37°C for 30 min to remove gelatine, washed in PBS containing 0.15% glycine, and blocked with PBS containing 0.5% fish skin gelatine and 0.1% BSA-c. Grids were incubated ON at 4°C with a primary antibody against RFP (1:50), followed by detection with 10-nm Protein A-gold particles (Cell Microscopy Core, UMC Utrecht). After immunolabeling, sections were fixed in 1% glutaraldehyde, rinsed six times with Milli-Q water, contrasted with 2% uranyl oxalate (pH 7.0) for 5 min, and embedded in a mixture of 1.8% methylcellulose and 0.4% uranyl acetate. Micrographs were acquired using a JEOL JEM-1011 transmission electron microscope equipped with a Veleta CCD camera (EMSIS, Münster, Germany). Image processing and analysis were conducted using Fiji^32^.

### Image processing and analysis

- **Tracking for live imaging** – Using the Fiji Macro *MTrackJ*, crops aligned and registered to minimize XY drift in the images acquired where processed into maximum intensity projections. Cells were then tracked over the entire time series acquired and results exported from the plugin were later copied into an Excel datasheet. These were the components then analysed via principal component analysis to identify the most important ones, which were then graphed and compared between the three developmental timepoints analysed.

## Notes

### Competing Interest Statement

The authors have declared no competing interest.

### Summary of Updates

Author order in the manuscript. The author list displayed on Biorxiv do not match with the author info on the manuscript itself. I needed to modify the order of the uploaded names.

### Funding

- NWO: Open Competition

